# A chromosome-scale genome assembly of the blow fly *Calliphora nigribarbis* and insights into species-specific genome evolution through comparative calliphorid genomics

**DOI:** 10.64898/2026.12.06.771789

**Authors:** Hiroki Fujii, Kouhei Toga, Hidemasa Bono

## Abstract

The winter-active blow fly *Calliphora nigribarbis* is forensically and epidemiologically important, yet genomic resources for this species remain limited. Here, we generated a high-quality *de novo* genome assembly of *C. nigribarbis* and performed comparative genomic analyses across 11 dipteran species using a unified pipeline. The 852.9 Mb assembly achieved high contiguity and completeness, with a scaffold N50 of 147.7 Mb and a Benchmarking Universal Single–Copy Orthologs (BUSCO) score of 99.5%. Computational Analysis of gene Family Evolution (CAFE5) analysis identified 273 expanded and 300 contracted gene families in *C. nigribarbis*. The gene families expanded in *C. nigribarbis* were enriched in innate immune defense, and the gene families involved in lipid metabolism- and transport-related processes were contracted. In contrast, gene families involved in lipid metabolism- and transport-related processes were expanded in the closely related *C. vomitoria*. Notably, the same lipid metabolic process showed opposite patterns of gene family evolution between the two species. Transcriptomic profiling of these expanded genes further confirmed active antimicrobial defense mechanisms, supported by stage-specific expression patterns and local tandem duplications. These findings provide a robust genomic foundation for *C. nigribarbis* and reveal contrasting evolutionary trajectories in immune and metabolic networks that may underlie ecological and physiological divergence within *Calliphora*.

## 1. Introduction

The blow fly *Calliphora nigribarbis* Vollenhoven is a necrophagous insect belonging to the family Calliphoridae (Order: Diptera) and is widely distributed throughout East Asia (Karagozlu et al., 2019). This species prefers cool climates and is recognized as a representative winter-active blow fly in Japan, remaining active from autumn through spring, with population peaks occurring in both spring and autumn (Kurahashi et al., 1994). Adult flies exhibit a temperate-adapted life cycle characterized by summer estivation and reproduction from late autumn through the following spring. In addition, *C. nigribarbis* possesses remarkable flight and dispersal abilities, as evidenced by its seasonal altitudinal migration and long-distance oversea dispersal (Kurahashi et al., 1991; Kurahashi and Suenaga, 1997). Furthermore, females exhibit an exceptionally long lifespan of approximately one year. As adults are strongly attracted to decaying organic matter and the larvae develop in animal carcasses, *C. nigribarbis* plays an important ecological role as a decomposer. Its frequent occurrence on carcasses during cooler seasons also makes it an important indicator species for estimating the postmortem interval (PMI) in forensic entomology (Oh et al., 2026; Kang et al., 2026).

The necrophagous feeding habit and high dispersal capacity of *C. nigribarbis* also suggest that this species may serve as a mechanical vector for pathogen transmission. Recent field studies have detected highly pathogenic avian influenza (HPAI) viruses in the digestive tracts of *C. nigribarbis*, and the viral gene sequences were identical to those isolated from infected wild birds in the surrounding areas (Sawabe et al., 2006; Fujita et al., 2024). Furthermore, DNA from multiple wild bird species has been detected in the digestive tracts of *C. nigribarbis* (Hino et al., 2026), suggesting that these flies acquire viruses while feeding on wild bird carcasses or feces. *C. nigribarbis* carrying viruses may subsequently disseminate pathogens between poultry farms or between wild birds and domestic poultry. Together, these findings highlight the need for a deeper understanding of the physiological and ecological characteristics of *C. nigribarbis*, not only from the perspective of forensic science but also in the context of infectious disease epidemiology and sanitary pest management.

Recent advances in long-read sequencing technologies have enabled the generation of high-quality genome assemblies and annotations for a wide range of insect species (Hotaling et al., 2021). Despite its ecological and epidemiological importance, genomic resources for *C. nigribarbis* remain limited, restricting our understanding of the molecular basis underlying its unique biological characteristics and its interactions with pathogens. In particular, chromosome-scale genomic resources for members of the family Calliphoridae remain scarce, limiting comparative genomic and evolutionary studies within this ecologically and medically important group (Parmar et al., 2025).

In this study, we generated a chromosome-scale genome assembly of *C. nigribarbis* using PacBio HiFi sequencing and Hi-C scaffolding, followed by comprehensive structural and functional genome annotation. We further performed comparative genomic and synteny analyses with closely related calliphorid species to investigate chromosomal conservation and identify lineage-specific genomic characteristics. Importantly, incorporating comparative genomics serves as a powerful framework to pinpoint lineage-specific gene family dynamics and metabolic/immune specializations, shedding light on how this species adapted to its cool-season niche. Overall, this chromosome-scale genomic resource provides a valuable foundation for future studies on the ecology, evolution, vector biology, and forensic applications of *C. nigribarbis*. It will also facilitate more accurate postmortem interval estimation and improve our understanding of the genetic basis underlying pathogen transmission and adaptation in this ecologically important blow fly.

## 2. Results

### 2.1 De Novo Genome Assembly and Quality Assessment

We successfully generated a chromosome-scale de novo genome assembly for *C. nigribarbis*. The assembly statistics and BUSCO completeness assessment demonstrate a highly contiguous and robust genome reconstruction, which is comparable, or even superior in contiguity and completeness, to the published genomes of closely related species, *Calliphora vomitoria* and *Calliphora vicina* (Table 1). The total genome size of *C. nigribarbis* was estimated to be 852.9 Mb. The assembly exhibited exceptional contiguity, with a scaffold N50 value of 147.7 Mb and a scaffold L50 of 3, indicating that the vast majority of the genome was assembled into high-quality scaffolds. Evaluating genome assembly completeness using the Diptera database (OrthoDB v10) yielded a BUSCO score of 99.5% (single-copy: 99.0%, duplicated: 0.5%), with only 0.3% fragmented and 0.2% missing genes.

**Table 1.** Genomic assembly and quality assessment of *C. nigribarbis* and comparative species.

|  | **Parameter** | ***C. nigribarbis***<br>**(in this study)** | ***C. vomitoria***<br>**(idCalVomi1.2)** | ***C. vicina***<br>**(idCalVici1.1)** |
|---|---|---|---|---|
| Assembly statistics | Length (Mb) | 852.9 | 707.6 | 706.5 |
|  | Scaffold N50 (Mb) | 147.7 | 130.6 | 131.7 |
|  | Scaffold L50 | 3 | 3 | 3 |
|  | No. of scaffolds | 219 | 136 | 117 |
|  | Longest scaffold (Mb) | 209.0 | 178.0 | 172.8 |
|  | GC% | 30.6 | 30.5 | 30.0 |
| Genome BUSCO assessment (diptera_odb10) | Complete | 99.5% | 99.1% | 99.0% |
|  | [single, duplicated] | [99.0%,0.5%] | [98.8%,0.3%] | [98.5%,0.5%] |
|  | Fragmented | 0.3% | 0.4% | 0.3% |
|  | Missing | 0.2% | 0.4% | 0.7% |

Note: Assembly statistics and BUSCO scores for *C. nigribarbis* were generated in this study. Statistics for comparative species (*C. vomitoria* and *C. vicina*) were retrieved from the original publications. Detailed assembly and BUSCO statistics for a broader set of 11 related species are provided in Supplementary Table S3.

To characterize the genomic repeat landscape, we performed *de novo* repeat identification using RepeatModeler. The genome of *C. nigribarbis* contains 570.16 Mb of repetitive sequences, accounting for 66.85% of the assembly (Table 2). In terms of total length, this repeat content was larger than those of *C. vomitoria* (444.12 Mb, 62.76%) and *C. vicina* (492.14 Mb, 64.81%), reflecting the larger total genome size of *C. nigribarbis* (853 Mb; Table 1). Among the classified transposable elements (TEs), DNA transposons represented the largest coverage (149.05 Mb, 17.47%), followed by LTR retrotransposons (96.28 Mb, 11.29%) and LINEs/non-LTR retrotransposons (80.00 Mb, 9.38%). Unclassified sequences constituted 243.35 Mb (28.53%) of the genome.

**Table 2.** Statistics of repeat sequence analysis in three Calliphora species.

| **Type** | ***C. nigribarbis*** |  | ***C. vomitoria*** |  | ***C. vicina*** |  |
|  | **Length (Mb)** | **% in genome** | **Length (Mb)** | **% in genome** | **Length (Mb)** | **% in genome** |
|---|---|---|---|---|---|---|
| DNA | 149.05 | 17.47 | 124.02 | 17.53 | 89.29 | 12.64 |
| LINEs | 80.00 | 9.38 | 62.05 | 8.77 | 53.40 | 7.56 |
| LTR | 96.28 | 11.29 | 69.19 | 9.78 | 99.28 | 14.05 |
| SINEs | 0.80 | 0.09 | 0.40 | 0.06 | 0.69 | 0.10 |
| Other* | 52.68 | 6.18 | 42.52 | 6.01 | 36.79 | 5.21 |
| Unclassified | 243.35 | 28.53 | 187.92 | 26.56 | 212.69 | 30.10 |
| Total | 570.16 | 66.85 | 444.12 | 62.76 | 492.14 | 64.81 |

\* Other includes rolling-circles, small RNAs, satellites, simple repeats, low-complexity repeats, and non-canonical retroelements (e.g., Penelope, Helitrons).

The GenomeScope profile based on *k*-mer analysis revealed a bimodal coverage distribution (Fig. 1a). A dominant peak at lower coverage indicated a moderate level of genomic heterozygosity (3.38%), while the minor peak at higher coverage represented the homozygous genomic regions. In addition, the Hi-C contact map demonstrated clear diagonal interaction blocks corresponding to chromosome-scale scaffolding (Fig. 1b).

**Figure 1.**
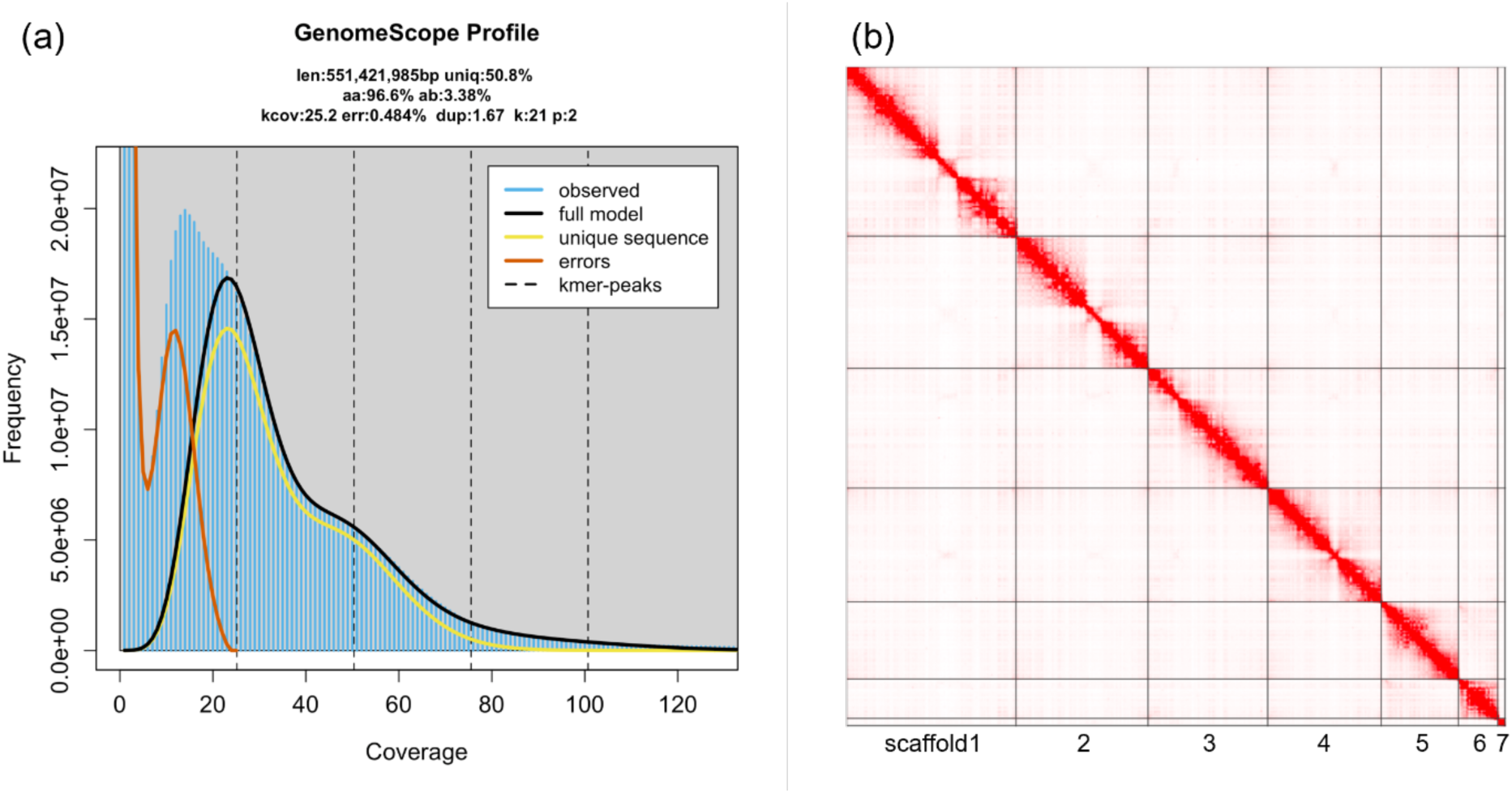
Genome assembly quality and scaffolding evaluation of *Calliphora nigribarbis*. (**a**) GenomeScope 2.0 profile based on *k*-mer analysis (*k* = 21) showing the distribution of *k*-mer coverage, estimated genome size, repeat content, and genomic heterozygosity (3.38%). (**b**) Hi-C contact map demonstrating chromosome-scale scaffolding. The distinct diagonal interaction blocks represent high-density intra-chromosomal contacts, confirming the highly contiguous assembly into major chromosomal units.

### 2.2 Gene Prediction and Functional Annotation

To elucidate the genomic architecture of *C. nigribarbis* and enable robust comparative analyses, we performed *de novo* gene prediction and functional annotation using a unified pipeline for all 11 dipteran species. Using BRAKER3, we identified a total of 13,508 protein-coding genes (16,515 transcripts) in the *C. nigribarbis* genome (Table 3). Across the three *Calliphora* species analyzed, the predicted gene counts were highly consistent, with 11,861 in *C. vomitoria* and 12,959 in *C. vicina*. Evaluating gene set completeness using BUSCO (diptera_odb10) demonstrated that *C. nigribarbis* achieved a completeness score of 97.9% (97.2% single-copy, 0.7% duplicated), outperforming its congeneric relatives *C. vomitoria* (91.7%) and *C. vicina* (97.1%) (Table 3). Detailed prediction statistics for all 11 dipteran species (ranging from 11,861 to 18,115 genes) are provided in Table S5. Functional annotation was subsequently performed using the Fanflow4Insects workflow. As summarized in Table 4, the vast majority of predicted genes were successfully annotated; 13,433 genes (99.4%) were assigned functional descriptions through homology searches against reference protein datasets and profile hidden Markov model searches (Pfam). Only 75 genes (0.6%) were classified as hypothetical proteins. These results underscore the high quality and representative nature of the *C. nigribarbis* gene set, providing a robust foundation for investigating evolutionary and functional divergence within the family Calliphoridae. Detailed statistics for all 11 dipteran species, including database-specific hit counts, are provided in Table S6.

**Table 3.** Statistics of protein-coding gene prediction and BUSCO evaluation in three Calliphora species.

|  |  | ***C. nigribarbis*** | ***C. vomitoria*** | ***C. vicina*** |
|---|---|---|---|---|
| Number of protein-coding genes |  | 13,508 | 11,861 | 12,959 |
| Number of transcripts |  | 16,515 | 13,602 | 15,756 |
| Gene set BUSCO assessment (diptera_odb10 n=3285) | Complete | 97.9% | 91.7% | 97.1% |
|  | [single, duplicated] | [97.2%, 0.7%] | [91.1%, 0.6%] | [96.6%, 0.5%] |
|  | Fragmented | 0.3% | 0.5% | 0.1% |
|  | Missing | 1.8% | 7.8% | 2.8% |

**Table 4.** Summary of functional annotation results in three Calliphora species.

| **Annotation Category** | **Reference (Protein ID)** | **Number of Gene Hits** |  |  |
|  |  | ***C. nigribarbis*** | ***C. vomitoria*** | ***C. vicina*** |
|---|---|---|---|---|
| Gene annotation by top hit<br>(GGSEARCH) | *Drosophila melanogaster* | 11,821 | 10,607 | 11,476 |
|  | *Calliphora vicina* | 12,393 | 11,011 | 12,080 |
|  | *Lucilia cuprina* | 12,270 | 11,004 | 12,016 |
|  | *Lucilia sericata* | 12,179 | 10,948 | 11,924 |
|  | *Musca domestica* | 12,247 | 10,866 | 11,837 |
|  | *Aedes aegypti* | 11,125 | 9,935 | 10,776 |
|  | *Anopheles gambiae* | 11,051 | 9,835 | 10,650 |
|  | *Culex quinquefasciatus* | 11,032 | 9,876 | 10,728 |
|  | *Homo sapiens* | 9,606 | 8,580 | 9,203 |
|  | *Caenorhabditis elegans* | 8,337 | 7,448 | 8,003 |
|  | *Mus musculus* | 9,402 | 8,461 | 9,045 |
|  | UniProtKB/Swiss-Prot | 11,159 | 9,960 | 10,769 |
| Genes annotated by HMMSCAN | Pfam domain database | 9,786 | 8,847 | 9,759 |
| All genes annotated at protein level |  | 13,433 | 11,800 | 12,882 |
| Hypothetical protein | Unannotated | 75 | 61 | 77 |
| Total |  | 13,508 | 11,861 | 12,959 |

### 2.3 Chromosomal Synteny and Structural Conservation Across Dipteran Species

To explore the structural evolution and conservation of the *C. nigribarbis* genome, we performed a synteny analysis comparing its assembly with those of other dipteran species. Although an initial set of 11 calliphorid and related species was analyzed for functional annotation, two species were excluded from this synteny analysis because their genome assemblies were not resolved at the chromosome level. Combining the remaining nine species with *Drosophila melanogaster* as an outgroup reference, we ultimately utilized a total of 10 chromosome-scale assemblies. Using Reciprocal Best Hit (RBH) results based on chromosomal coordinates, we visualized the syntenic relationships across the entire genome (Fig. 2).

**Figure 2.**
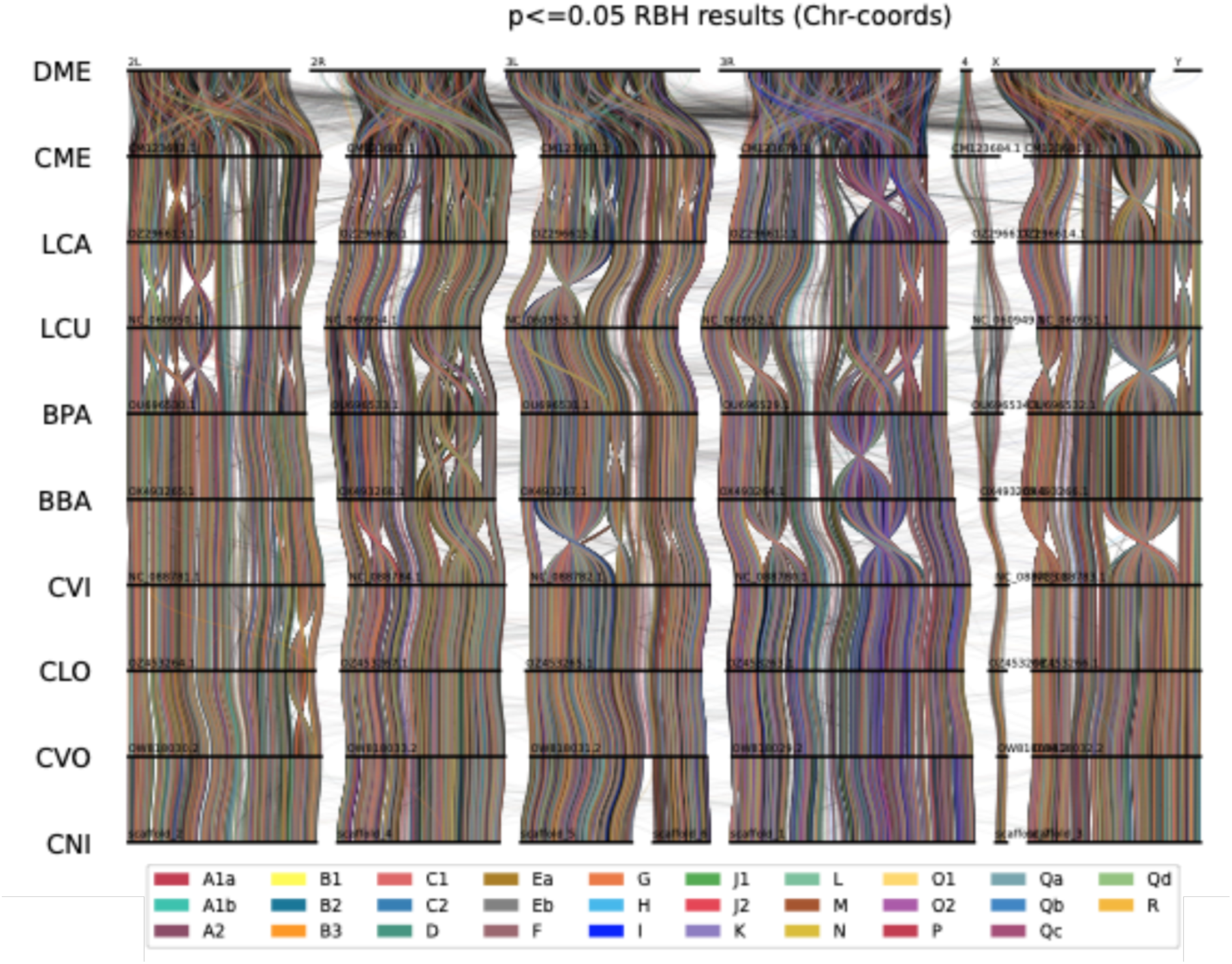
Chromosomal synteny and macro-structural conservation across ten dipteran genomes. Pairwise syntenic connections were reconstructed using reciprocal best hit (RBH) orthologs based on chromosomal coordinates. *Drosophila melanogaster* (DME) serves as the reference genome at the top, followed by *Chrysomya megacephala* (CME), *Lucilia caesar* (LCA), *Lucilia cuprina* (LCU), *Bellardia pandia* (BPA), *Bellardia bayeri* (BBA), *Calliphora vicina* (CVI), *Calliphora loewi* (CLO), *Calliphora vomitoria* (CVO), and *Calliphora nigribarbis* (CNI) at the bottom. Collinear ribbons connecting homologous gene pairs are color-coded by ancestral linkage groups. The vertical orientation illustrates broad macro-syntenic preservation across Muller elements, highlighting chromosome-scale continuity in *C. nigribarbis*.

The synteny plot reveals a remarkably high level of structural conservation among the *Calliphora* species and other closely related calliphorids, corresponding to the conserved Muller elements (A–F) represented by the chromosomal arms of *D. melanogaster* (Muller, 1940; Schaeffer, 2018). The collinear ribbons, color-coded by reconstructed ancestral linkage groups (ALGs), show minimal large-scale inter-chromosomal rearrangements, indicating that the ancestral dipteran chromosomal architecture has been largely maintained throughout the radiation of these lineages.

Notably, *C. nigribarbis* exhibited extensive synteny blocks across all major chromosomal scaffolds. However, in the region corresponding to the 3L chromosome of *D. melanogaster* (Muller element D), a distinct split pattern was observed in *C. nigribarbis*, where the syntenic signals are divided between scaffold 5 and 6. Whether this structural feature arises from biological characteristics specific to this lineage or from assembly limitations within highly repetitive regions remains to be determined. Although a split between scaffolds 5 and 6 was detected, extensive synteny was observed across major chromosomes of *C. nigribarbis*, supporting the overall structural consistency of the assembly and its suitability for comparative genomic analyses.

### 2.4 Evolutionary Dynamics of Gene Family Expansions and Contractions

To characterize gene family evolution in blow flies, we analyzed the expansions and contractions of gene families across the 11 dipteran species using the CAFE5 framework. The reconstructed gene family size evolution along the phylogenetic tree (Fig. 3a) reveals a dynamic turnover of gene content throughout the diversification of the Calliphoridae family.

**Figure 3.**
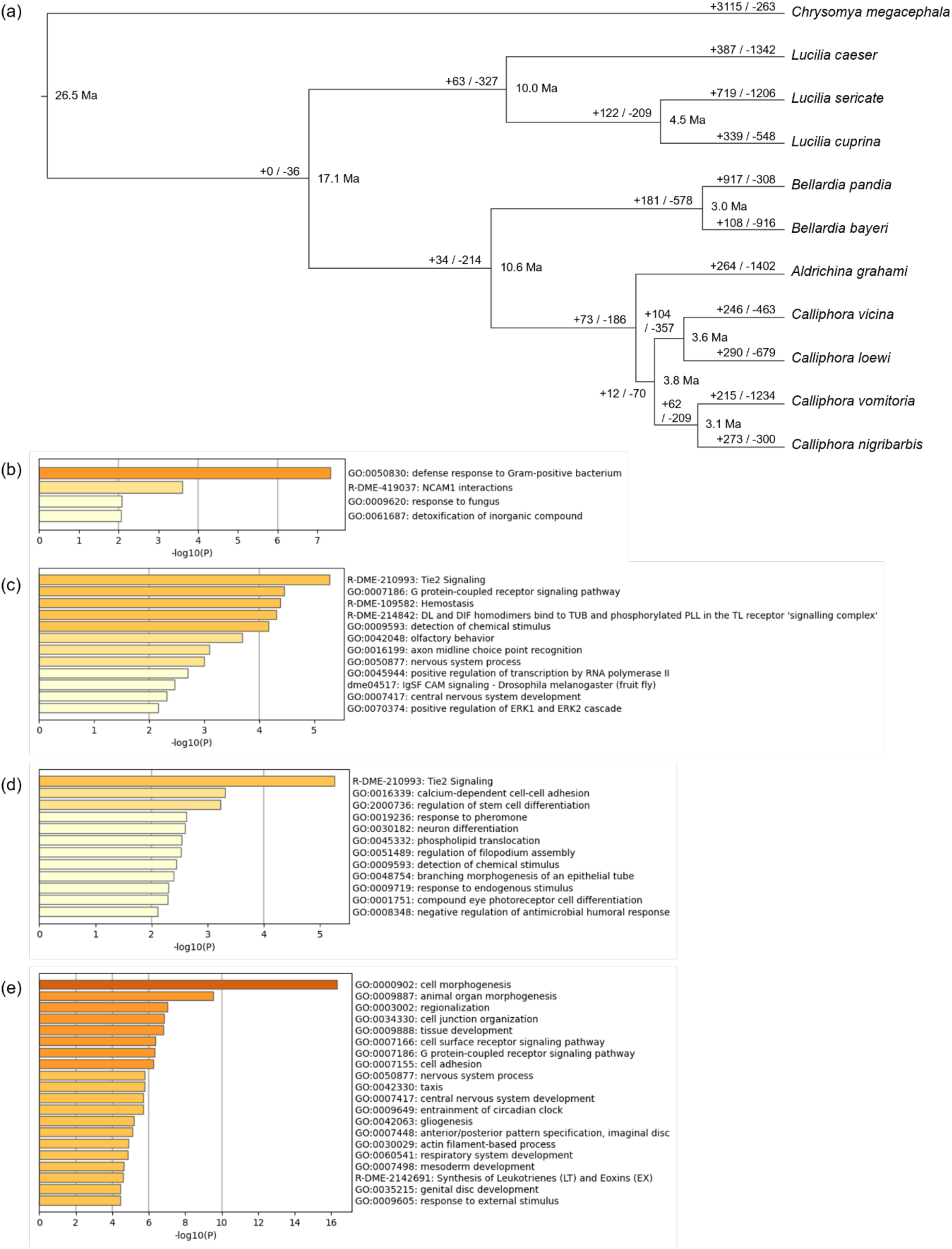
Gene family evolution and functional enrichment analysis among 11 dipteran species. (**a**) Calibrated ultrametric phylogenetic tree inferred by IQ-TREE and MCMCTREE. Numbers above branches indicate the estimated counts of expanded (+) and contracted (-) gene families computed by CAFE5. Estimated divergence times (million years ago, MYA) are shown at key nodes. (**b**–**e**) Functional enrichment analysis (Metascape) for expanded and contracted gene families in *Calliphora nigribarbis* and *Calliphora vomitoria*: (**b**) expanded gene families in *C. nigribarbis*, (**c**) contracted gene families in *C. nigribarbis*, (**d**) expanded gene families in *C. vomitoria*, and (**e**) contracted gene families in *C. vomitoria*. Bar length represents statistical significance (− log_10_(*P*-value)).

In the *C. nigribarbis* lineage, we identified 273 expanded and 300 contracted gene families. Functional enrichment analysis of these gene sets provided insights into species-specific adaptations. The expanded gene families in *C. nigribarbis* are most significantly enriched in the Gene Ontology (GO) term related to innate immune defense, specifically “defense response to Gram-positive bacterium” (GO:0050830) (Fig. 3b). Conversely, genes in contracted gene families were enriched in functional clusters represented by the terms “Tie2 signaling” (R-DME-210993), “G protein-coupled receptor signaling pathway” (GO:0007186), “Hemostasis” (R-DME-109582), “DL and DIF homodimers bind to TUB and p-PLL in the Toll receptor signaling complex” (R-DME-214842), and “Detection of chemical stimulus” (GO:0009593) (Fig. 3c). Within the “Tie2 signaling” cluster, specific child terms were related to lipid metabolism and transport—such as plasma lipoprotein remodeling, LPL/LIPC-related lipase activity, and MAPK family signaling (Table S8).

In comparison, the *C. vomitoria* lineage exhibited a contrasting evolutionary trajectory. Among its 215 expanded gene families, the most prominent functional enrichment was the same lipid-processing cluster (“Tie2 signaling”, R-DME-210993) (Fig. 3d). Furthermore, the 1,234 contracted gene families in *C. vomitoria* (Fig. 3e) were heavily enriched in a wide range of morphological and developmental processes, such as cell morphogenesis, animal organ morphogenesis, regionalization, tissue development, and cell junction organization.

### 2.5 Expression Dynamics of Expanded Gene Families in *C. nigribarbis*

To elucidate the physiological deployment of the expanded gene families in *C. nigribarbis*, we examined the transcriptional profiles of constituent genes belonging to the primary expanded GO category, “defense response to Gram-positive bacterium” (GO:0050830; Figs 3b,4). Heatmap visualization incorporating orthogroup (OG) classifications revealed distinct stage- and sex-biased expression dynamics across these representative immune effectors and associated genes (Fig. 4). Specifically, several expanded families exhibited consistent stage-specific expression across their constituent paralogs. During early larval development (1st to 3rd instars), marked transcript enrichment was observed for *cecropin B* (*CecB*, belonging to OG0000130) and the serine protease *Jon65Aiv* (OG0000039). In contrast, *cecropin A* (*CecA*, OG0000274) and *cecropin C* (*CecC*, OG0004104) showed prominent expression during pupal and adult female stages, while odorant-binding protein 99c (*Obp99c*, OG0000147) displayed adult-specific upregulation in both males and females (Fig. 4).

**Figure 4.**
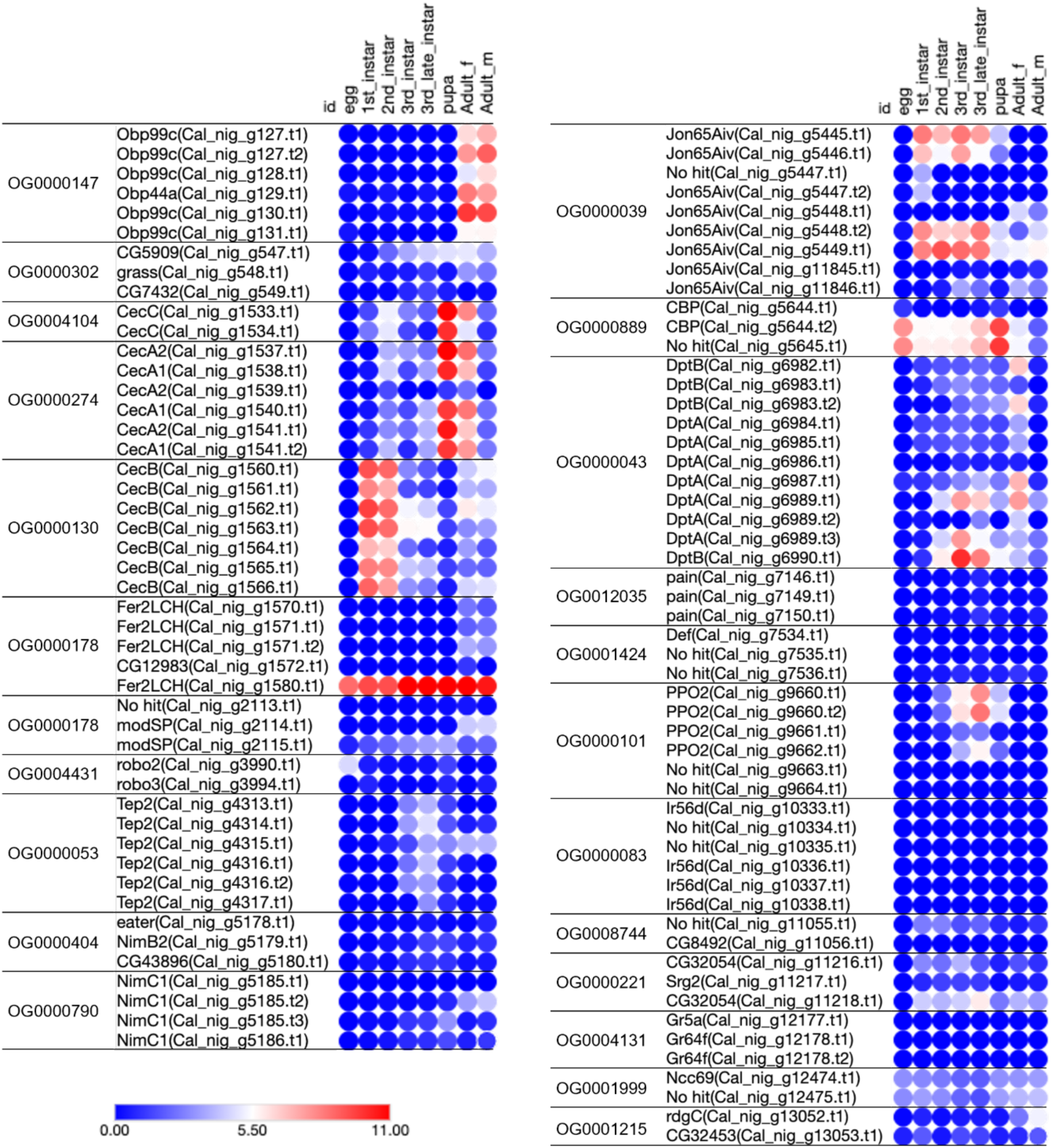
Stage- and sex-specific expression profiles of expanded genes in *Calliphora nigribarbis*. Heatmap displaying relative expression levels of all annotated transcripts for selected expanded gene families across various developmental stages and sexes (egg, 1st instar, 2nd instar, 3rd instar, 3rd late instar, pupa, adult female [Adult_f], and adult male [Adult_m]). Genes and transcripts are grouped by orthogroup (OG) classifications. Color intensity corresponds to log_2_(TPM + 1)-transformed expression values, ranging from blue (0.00) to red (11.00). Sequentially numbered gene identifiers highlight physically adjacent genes resulting from local tandem duplication events.

In contrast to these patterns, *diptericin* genes (*DptA* and *DptB*, OG0000043) demonstrated distinct expression partitioning among individual transcripts within the same orthogroup: Cal_nig_g6989.t3 and Cal_nig_g6990.t1 exhibited particularly high expression during larval stages, Cal_nig_g6989.t1 maintained elevated transcript levels in both larvae and adult females, and the remaining *diptericin* transcripts were predominantly expressed in adult females (Fig. 4). These divergent dynamics within OG0000043 suggest functional diversification among duplicated gene copies.

Furthermore, physical genomic mapping confirmed that the constituent genes within these expanded orthofamilies are indeed organized into tandemly duplicated gene clusters located sequentially on the scaffolds (Fig. S1).

## 3. Discussion

### 3.1 Structural Integrity of the Genome Assembly and Insights into Chromosomal Evolution

In this study, we generated a chromosome-scale *de novo* genome assembly of the blow fly *Calliphora nigribarbis* (852.9 Mb, scaffold N50: 147.7 Mb, BUSCO completeness: 99.5%), providing a valuable genomic resource for this winter-active species of forensic and epidemiological relevance. Repetitive elements accounted for 66.85% (570.16 Mb) of the *C. nigribarbis* genome, exceeding those estimated for *C. vomitoria* (62.76%) and *C. vicina* (64.81%) using the same pipeline. In dipterans, variations in transposable element accumulation are well-established drivers of genome size evolution (Sessegolo et al., 2016). This indicates that the larger genome size of *C. nigribarbis* is largely driven by the expansion of repetitive sequences. Although high repeat content can complicate assembly, *C. nigribarbis* exhibited high contiguity and gene-space completeness (97.9% BUSCO on predicted genes), confirming that repeat expansion did not compromise assembly quality and providing a robust foundation for comparative genomics in Calliphoridae.

Chromosome-scale synteny analysis revealed broad preservation of the six classical Muller elements (A–F), indicating substantial conservation of ancestral dipteran chromosomal organization. A notable exception occurred in Muller element D (homologous to 3L in *Drosophila melanogaster*), where syntenic signals were divided between Scaffold 5 and Scaffold 6. Genome-wide Hi-C contact maps demonstrated sharp block boundaries without inter-scaffold interaction signals. While this split may reflect genuine structural independence or lineage-specific chromosomal fission, technical limitations such as unmappable repetitive arrays or low restriction-site density at boundary regions cannot be ruled out. Thus, ultralong-read sequencing or physical mapping will be required to conclusively distinguish a true rearrangement from a scaffolding gap (Jain et al., 2018).

### 3.2 Gene Family Evolution and Functional Diversification in *C. nigribarbis*

Comparative analysis of gene family evolution using CAFE5 revealed substantial lineage-specific turnover across 11 dipteran species. Notably, *C. nigribarbis* (273 expansions, 300 contractions) and its close relative *C. vomitoria* (215 expansions, 1,234 contractions) exhibited contrasting functional profiles corresponding to their divergent seasonal niches. In *C. vomitoria*, a predominantly warm-season species, gene family expansions were most prominently enriched in lipid-processing networks represented by “Tie2 signaling” (R-DME-210993). Because sustained flight imposes extreme metabolic demands and relies heavily on the rapid mobilization and transport of lipid-derived energy substrates (Arrese and Soulages, 2010), this expansion likely enhances lipid processing capacity and metabolic throughput. This biophysical advantage may support vigorous flight activity and dispersal, facilitating rapid carcass localization under intense warm-season competition (MacInnis and Higley, 2020; Dawson et al., 2022; Maisonhaute and Forbes, 2021).

In contrast, *C. nigribarbis* operates in a cool-season niche, migrating to lowlands in early winter to exploit decaying organic matter and fecal material (Kurahashi et al., 1991; Fujita et al., 2024). Under low temperatures, resource competition is relaxed, but cold ambient temperatures significantly retard larval development, resulting in prolonged exposure to microbially complex substrates (Donovan et al., 2006). To maintain cellular function in the cold, *C. nigribarbis* accumulates exceptionally high proportions of palmitoleic acid (C16:1; >40% of total fatty acids), a low-melting-point unsaturated fatty acid that maintains membrane fluidity (Moribayashi et al., 2007). Because low temperatures generally constrain rapid lipid mobilization through membrane rigidification and reduced enzymatic accessibility (Enriquez and Teets, 2025), this biophysical adaptation via C16:1 may explain the genomic contraction of lipid-processing networks in *C. nigribarbis*. Consequently, greater evolutionary priority may be placed on enduring extended bacterial exposure during prolonged larval development, driving lineage-specific expansions of innate immune gene families targeting bacterial pathogens such as antimicrobial peptides (AMPs).

### 3.3 Transcriptional Support for Expanded Immune-Related Gene Families in *C. nigribarbis*

Transcriptomic profiling of the expanded gene families belonging to “defense response to Gram-positive bacterium” (GO:0050830) confirmed widespread, robust expression of these effector genes, indicating active functional deployment rather than pseudogenization. Given that low temperatures prolong larval development on microbially complex, decaying carrion, this active transcription likely reflects an elevated evolutionary requirement for sustained antimicrobial defense. Furthermore, physical genomic mapping confirmed that these expanded orthofamilies reside in tandemly duplicated clusters on the scaffolds (Fig. S1). The stage- and sex-biased co-expression of these adjacent duplicates suggests that they may share common regulatory architectures, enabling rapid, high-dose deployment or fine-tuned developmental partitioning of immune effectors (Sackton et al., 2007; Waterhouse et al., 2007).

The stage- and sex-biased expression of these effectors points to dynamic functional partitioning across the life cycle. The early larval expression of *cecropin B* (*CecB*) and serine protease *Jon65Aiv* provides a plausible mechanism for pre-emptive defense against bacterial colonization during initial feeding. Importantly, *diptericin* (*Dpt*) paralogs exhibited distinct expression partitioning within the same orthogroup (OG0000043): specific transcripts (e.g., Cal_nig_g6989.t3 and Cal_nig_g6990.t1) were predominantly active in larvae, whereas others were strongly biased toward adult females. The larval-active *Dpt* transcripts likely provide direct protection against Gram-negative pathogens during extended larval feeding on microbially dense substrates. On the other hand, the female-biased upregulation of other *Dpt* transcripts is consistent with two non-exclusive adaptive scenarios: protecting maternal reproductive tissues from infection during oviposition on microbe-dense substrates (Belmonte et al., 2020; Deng et al., 2022) and provisioning eggs with maternal AMPs via trans-generational immune priming (TGIP) (Tetreau et al., 2019, 2020; Belmonte et al., 2020). Given that flies lack the behavioral parental care seen in burying beetles to cleanse carcasses (Rozen et al., 2008), this maternal molecular investment—particularly involving *Dpt*, which undergoes rapid diversification under arms races with bacteria (Lemaitre and Hoffmann, 2007; Hanson et al., 2016)— represents a key counterstrategy to protect vulnerable offspring from microbial competitors.

Additionally, the pupal and adult upregulation of *cecropin A/C* (*CecA/C*) and *Obp99c* within this enriched pathway suggests stage-specific physiological requirements during later development. During metamorphosis and adult eclosion, heightened expression of specific immune effectors like *CecA/C* may help manage potential microbial threats during tissue remodeling or protect emerging adults. Furthermore, the concurrent upregulation of *Obp99c* in adults, co-enriched alongside classical immune effectors, hints at a functional link between chemosensation and physiological immunity (Kannan et al., 2022). Beyond nutrient localization, insect OBPs are increasingly recognized as versatile mediators bridging chemical perception and immune responses, with recent evidence suggesting that specific OBPs modulate Toll-pathway signaling upon exposure to microbial volatiles (Zhang et al., 2023). While speculative, the co-enrichment of *Obp99c* with classical immune genes highlights a candidate pathway where *C. nigribarbis* coordinates sensory detection of microbial environments with downstream immune readiness during adult behaviors.

Importantly, because each RNA-seq condition relied on a single biological sample (*n* = 1), these observed patterns should be regarded as speculative hypotheses rather than definitive evidence of stage- or sex-specific regulation. Nevertheless, the active transcription of these expanded pathways offers useful candidate mechanisms for ecological specialization in *C. nigribarbis*, highlighting priority targets for future experimental validation using biological replicates and functional assays.

In conclusion, this study provides a chromosome-scale *de novo* genome assembly and comprehensive functional annotation for the winter-active blow fly *Calliphora nigribarbis*. The high contiguity and completeness of the assembly establish a fundamental genomic resource for comparative and functional studies within Calliphoridae. By applying a unified analytical pipeline across 11 dipteran species, we uncovered lineage-specific evolutionary trajectories between two closely related species with contrasting seasonal ecologies. Expanded gene families in *C. nigribarbis* were prominently enriched in innate immune defense, whereas *C. vomitoria* exhibited expansions in lipid metabolism- and transport-related processes. Notably, shared lipid metabolism and signaling pathways exhibited opposite directions of gene family evolution between the two species. Transcriptomic profiling of these expanded families in *C. nigribarbis* consistently highlighted active antimicrobial defense mechanisms, providing functional support for the maintenance of this expanded immune repertoire during its larval and adult life stages. Together with the conserved macro-synteny revealed across dipteran chromosomes, these genomic and transcriptomic resources offer critical insights into the genomic basis of ecological adaptation and functional diversification in blow flies, with broad applications for forensic entomology and vector epidemiology.

## 4. Experimental Procedures

### 4.1 Insects

*C. nigribarbis* were collected from fields in Hiroshima city (Hiroshima, Japan) in December 2024. Adult insects, larvae, pupae, and eggs were reared at 20 °C and 50% relative humidity under a photoperiod 11 hour light and 13 hour darkness.

### 4.2 DNA Extraction and Genome Sequencing

The genomic DNA of *C. nigribarbis* was extracted from the thorax of an adult male using a NanoBind PanDNA Kit (PacBio, Menlo Park, CA, USA). *C. nigribarbis* genomic DNA was fragmented to a target size of approximately 15 kb using the g-TUBE (Covaris, Woburn, MA, USA). Fragmented DNA was then purified using SMRTbell cleanup beads (PacBio, Menlo Park, CA, USA). A sequence library was prepared using the SMRTbell Prep Kit 3.0 (PacBio) and loaded on the Sequel II sequencing plate 2.0 with on-plate loading concentrations of 90 pM. The libraries were sequenced using Sequel IIe (PacBio). Samples were sequenced using the SMRTCell 8 M tray on the Sequel IIe platform with 30 h of movie time.

Tissue from the head of an adult male *C. nigribarbis* sample was processed to construct Hi-C library using a Dovetail AssemblyLink Kit (Dovetail Genomics, Scotts Valley, CA, USA) by following the manufacturer’s instructions. The Hi-C sequencing was performed using 150-bp paired-end reads on the Illumina NextSeq2000 platform (Illumina, San Diego, CA, USA), yielding a total of 49.7 Gb of sequencing data.

### 4.3 De Novo Genome Assembly, Chromosome Scaffolding, and Quality

Assessment

HiFi reads generated from PacBio sequencers were assembled into primary contigs using Hifiasm v0.25.0 with the --primary option (Cheng et al., 2021). Chromosome-scale scaffolding was subsequently performed using YaHS v1.2.2 (Zhou et al., 2023) by integrating the Illumina Hi-C sequencing reads. Assembly statistics at both contig and scaffold levels were assessed using QUAST v5.3.0 (Gurevich et al., 2013).

Gene set completeness was evaluated using the Benchmarking Universal Single-Copy Orthologs (BUSCO) v5.5.0 (Manni et al., 2021) with the diptera_odb10 lineage dataset (Kriventseva et al., 2019). Prior to assembly, GenomeScope 2.0 (*k* = 21) was used to estimate genome size, heterozygosity, and repeat content based on k-mer frequency distributions of HiFi reads (Ranallo-Benavidez et al., 2020).

### 4.4 RNA Sequencing

Total RNA was extracted from multiple developmental stages, including adults, 1st instar, 2nd instar, 3rd instar, 3rd late instar larvae, pupae, eggs, male, and female using an RNeasy Mini Kit (Qiagen, Hilden, Germany). The extraction was performed once for each growth stage. RNA libraries were constructed using a NEBNext Ultra II Directional RNA Library Prep Kit (New England Biolabs, Ipswich, MA, USA) and sequenced on the Illumina NextSeq2000 platform, generating 150-bp paired-end reads. All sequence accession numbers are listed in Table S1.

### 4.5 Gene Prediction and Functional Annotation

To eliminate methodological biases in comparative analyses, transcriptomic data processing and gene prediction were performed uniformly across all 11 dipteran species. First, transposable elements (TEs) and repetitive sequences were identified *de novo* for *C. nigribarbis* and ten comparative species (*C. vomitoria* (Sivell, 2023), *C. vicina* (Sivell, 2025), *C. loewi* (GenBank accession: GCA_982340765.1), *Aldrichina grahami* (Meng et al., 2020), *Bellardia pandia* (Falk, 2021), *B. bayeri* (Falk and Akinmusola, 2024), *Lucilia caesar* (Falk et al., 2026), *L. sericata* (Davis et al., 2021), *L. cuprina* (Anstead et al., 2015), and *Chrysomya megacephala* (Ren et al., 2025)) using RepeatModeler v2.0.6 (Flynn et al., 2020). The resulting species-specific libraries were merged with the Dfam TEtools v1.92 database (Storer et al., 2021) (https://github.com/Dfam-consortium/TETools) to construct a comprehensive consensus repeat library. To ensure traceability across species, unique identifiers were assigned to each sequence header prior to clustering. Redundant sequences were then removed using CD-HIT-EST v4.8.1 (identity threshold 0.9, coverage threshold 0.8) (Li and Godzik, 2006). Finally, repetitive regions in all 11 genome assemblies—including the newly sequenced *C. nigribarbis* and ten public genomes (Table S3)—were soft-masked using RepeatMasker v4.1.9 (Smit et al., 2013–2015) with the unified library.

For species utilizing transcriptomic evidence, raw RNA-Seq reads—including the newly generated *C. nigribarbis* data from Section 4.4 and publicly available transcriptomic datasets retrieved from public databases (detailed in Table S2)—were subjected to identical preprocessing and mapping pipelines. Quality control and adapter trimming were uniformly performed using Trim Galore! (v0.6.10) (Krueger et al., 2023) with the ‘--paired’ option, incorporating Cutadapt (v2.6) (Martin, 2011) to remove low-quality bases. The cleaned RNA-Seq reads were subsequently mapped to their respective genome assemblies using HISAT2 (v2.2.2) with the ‘-q --dta’ options (Kim et al., 2019). The resulting SAM files were converted into coordinate-sorted BAM files using SAMtools (Li et al., 2009).

Gene prediction was then performed on the soft-masked genomes using BRAKER3 (Gabriel et al., 2024). To maximize prediction accuracy, the input evidence criteria were optimized based on data availability for each species. For *C. nigribarbis* and nine comparative species with available transcriptomic data, gene prediction was supported by two layers of extrinsic evidence: the uniformly processed RNA-Seq alignments (BAM files) and the Arthropoda protein dataset from OrthoDB (Kuznetsov et al., 2023). For species lacking available RNA-Seq data (namely, *B. pandia*), gene prediction was driven solely by the OrthoDB protein dataset as extrinsic evidence.

To prepare the predicted protein sequences for downstream ortholog inference, representative amino acid sequences (one protein per gene) were extracted. For *Drosophila melanogaster*, transcript and protein sequences were extracted from Ensembl (Yates et al., 2022). For the other ten dipteran species predicted via BRAKER3, the longest protein isoform for each gene locus was specifically filtered and extracted using AGAT v1.4.0 to retain exactly one representative protein per gene and remove alternative splicing variants (Dainat, 2020). The completeness of these finalized, filtered gene sets was evaluated using BUSCO v5.2.2 with ‘diptera_odb10’.

Functional annotations were assigned via a modified Fanflow4Insects workflow (Bono et al., 2022) against reference protein datasets of *Homo sapiens*, *Mus musculus*, *Caenorhabditis elegans*, dipteran insects (*Drosophila melanogaster*, *Calliphora vicina*, *Lucilia cuprina*, *Lucilia sericata*, *Musca domestica*, *Aedes aegypti*, *Anopheles gambiae*, and *Culex quinquefasciatus*), and UniProtKB/Swiss-Prot (The UniProt Consortium et al., 2023) using GGSEARCH v36.3.8g (Pearson and Lipman, 1988) and HMMSCAN in HMMER v3.3.2 (Eddy, 2011) (last accessed on 2 June 2026).

### 4.6 Synteny and Chromosome Rearrangement Analysis

Chromosomal synteny and rearrangement analyses were performed using Oxford Dot Plots v0.3.7 (odp) to assess macro-synteny and chromosomal evolution within the dipteran lineage (Schultz et al., 2023). To ensure high-quality chromosomal-level comparisons, the analysis was restricted to nine species with chromosome-scale assemblies, excluding two species that lacked such contiguity. *Drosophila melanogaster* was included as a reference species, with its genomic data retrieved from Ensembl Genomes. For all selected species, the representative one-protein-per-gene datasets prepared as described above were used to identify comprehensive sets of one-to-one reciprocal best hit (RBH) orthologs for all pairwise combinations. Based on these orthologous gene coordinates, Ancestral Linkage Groups (ALGs) were reconstructed to trace chromosomal collinearity and identify conserved syntenic blocks. In the odp visualization, the chromosome sort order (optimal-chr-or) was automatically optimized to minimize ribbon crossings, thereby reflecting macro-syntenic conservation. The resulting synteny plots were used to evaluate structural stability, identify chromosome fusion or fission events, and investigate potential physical linkages for scaffolding in the *C. nigribarbis* genome assembly (minimum scaffold size: 1 Mb).

### 4.7 Phylogenetic reconstruction and evolutionary time calibration

For genomic comparative analyses, a species tree was reconstructed using IQ-TREE v3.1.2 (Minh et al., 2020). Single-copy orthologs were identified by OrthoFinder v3.1.2 (Emms and Kelly, 2019) and aligned using MAFFT v7.526 (Katoh and Standley, 2013) and trimAl v1.5.rev1 (Capella-Gutiérrez et al., 2009). For evolutionary time calibration, we employed MCMCTREE v4.10.10 (within the PAML package) (Yang, 2007). We reconstructed an ultrametric tree using secondary calibration points from TimeTree (http://www.timetree.org/) (Kumar et al., 2017), with the tree topology constrained by the results from IQ-TREE. Specifically, divergence time constraints were applied to two key nodes based on estimates retrieved from TimeTree: the split between *Chrysomya* and *Lucilia* was constrained to 25–35 million years ago (MYA), and the split between *Lucilia* and *Calliphora* was constrained to 16.3–17.6 MYA. The birth-death prior for branch rates was set as BDparas = 1 1 0.1 to account for the stochastic nature of species diversification.

### 4.8 Gene family evolution analysis

Evolutionary dynamics of gene family expansions and contractions were analyzed using CAFE5 v5.1 (Mendes et al., 2021). A gene copy number matrix derived from OrthoFinder orthogroups served as the input. We implemented a multi-*λ* birth-death model to estimate lineage-specific duplication and loss rates, focusing on the branch leading to the divergence between *C. vomitoria* and *C. nigribarbis*. Gene families with significant size alterations (*p* < 0.05) along this branch were identified. The gene family evolution across the phylogenetic tree was visualized using cafeplotter (Shiraishi, 2023). To evaluate their functional implications, the corresponding protein sequences were mapped to *Drosophila melanogaster* orthologs, and GO enrichment analysis was performed using Metascape (Zhou et al., 2019).

4.9 Functional implications of expressed gene families in *C. nigribarbis*

To examine the transcriptional patterns of the expanded gene families identified in *C. nigribarbis*, we integrated the gene expansion results with stage- and sex-specific RNA-seq data. Transcript abundances (TPM) across developmental stages and sexes were quantified using kallisto v0.51.1 (Bray et al., 2016) based on the RNA-seq reads generated in Section 4.4. Whereas orthogroup identification and gene family expansion analyses were conducted using primary transcripts (longest protein-coding isoform per gene), expression quantification was performed against all annotated transcripts to capture transcript-level expression dynamics. Particular focus was placed on genes belonging to the primary enriched GO category in *C. nigribarbis*-expanded gene families, “defense response to Gram-positive bacterium” (GO:0050830; Fig. 3b). For all constituent genes in this category, orthogroup identifiers (OG numbers), gene IDs, transcript IDs, and functional annotations were extracted. To facilitate comparison across a wide dynamic range, TPM values were transformed using log_2_(TPM + 1), and relative expression heatmaps were constructed using Morpheus (Broad Institute; https://software.broadinstitute.org/morpheus) to visualize expression dynamics across life stages and sexes.

## Acknowledgements

We express our sincere gratitude to Dr. Hiromu Kurahashi for his invaluable advice and expertise regarding the collection and ecological characteristics of the blow flies. We also thank Ms. Yoshiko Honda for her dedicated assistance with field sampling and laboratory rearing of *Calliphora nigribarbis*. This study was supported by the Subsidy for Health and Medical Industry Creation Support Projects (Hiroshima Prefecture), and Support for the acquisition of industrial genome data funded by corporate hometown tax contributions from Higashi-Hiroshima City. During the preparation of this manuscript, the authors used Gemini (Google) for language editing, manuscript proofreading, and structuring the Graphical Abstract layout. The authors reviewed and edited the generated content and take full responsibility for the final content of the manuscript.

## Supplemental materials

The following supporting information can be downloaded from figshare: https://doi.org/10.6084/m9.figshare.34067256 (accessed on 5 October 2026)

Figure S1. Physical genomic mapping and local tandem duplication clusters of expanded immune gene families in *Calliphora nigribarbis*.

Figure S2. Molecular phylogenetic trees of primary transcripts for expanded immune gene families across 11 dipteran species.

Table S1. Metadata and NCBI BioProject accessions of newly generated genomic, Hi-C, and transcriptomic datasets for *Calliphora nigribarbis*.

Table S2. Summary of public transcriptomic datasets utilized for gene prediction.

Table S3. Summary of genomic datasets and assembly statistics for *Calliphora nigribarbis* and comparative dipteran species.

Table S4. Statistics of repeat sequence classification across 11 dipteran species.

Table S5. Statistics of protein-coding gene prediction and BUSCO evaluation across 11 dipteran species.

Table S6. Summary of functional annotation results across 11 dipteran species.

Table S7. Functional Enrichment Analysis of Expanded Gene Families in *Calliphora nigribarbis*

Table S8. Functional Enrichment Analysis of Contracted Gene Families in *Calliphora nigribarbis*

Table S9. Functional Enrichment Analysis of Expanded Gene Families in *Calliphora vomitoria*

Table S10. Functional Enrichment Analysis of Contracted Gene Families in *Calliphora vomitoria*

## Author contributions

Hiroki Fujii: Conceptualization; formal analysis; software; data curation; visualization; writing – original draft; funding acquisition. Kouhei Toga: Conceptualization; methodology; writing – review and editing; supervision. Hidemasa Bono:

Conceptualization; methodology; writing – review and editing; supervision; project administration; funding acquisition. All authors read and approved the final manuscript.

## Data availability statement

The assembled genome sequence and raw sequencing data generated in this study have been deposited in the DDBJ/NCBI/ENA databases under the umbrella BioProject accession number PRJDB45768 (BioSample accession numbers SAMD02109219–SAMD02109228). The primary chromosome-scale assembly of *Calliphora nigribarbis* is available under the accession numbers BAANGX010000001–BAANGX010000219. Raw sequence reads were deposited in the DDBJ Sequence Read Archive (DRA) under Run accession numbers DRR1207413 (PacBio HiFi genomic reads), DRR1207414 (Illumina Hi-C reads), and DRR1207415–DRR1207422 (developmental and sex-specific RNA-Seq reads; see Table S1 for full details). Gene prediction, functional annotation files, and secondary analysis datasets are publicly available at figshare (https://doi.org/10.6084/m9.figshare.34067256, accessed on 26 November 2026).

